# Fast and Slow Routes to Meaning: Reading Speed Reconfigures Neural Dynamics of Orthographic, Lexical, and Semantic Processing

**DOI:** 10.64898/2026.12.06.771776

**Authors:** Anastasia Neklyudova, Gurgen Soghoyan, Olga Martynova, Olga Sysoeva

**Author notes:** corresponding author’s.

## Abstract

Reading demands rapid integration of orthographic, lexical, and semantic information, yet how reading speed shapes neural dynamics remains unclear. We recorded magnetoencephalogram (MEG) in 31 adults reading narrative texts in a rapid serial visual presentation (RSVP) paradigm at fast (150 ms/word) and slow (500 ms/word) rates. Temporal Response Functions (TRFs) were estimated for word length, word frequency and semantic dissimilarity while controlling for word onset. Fast reading enhanced early occipito-parietal tracking of word length (70-206 ms) while slow reading recruited later right fronto-temporal clusters (146–206, 198-290, 396-500 ms). Frequency effects were stronger in the fast condition over temporal regions (190-428 ms). Semantic dissimilarity showed two components: an early mechanism (54–126 ms) present in both conditions but most robust in fast reading and a late mechanism (146–482 ms) selectively recruited during slow reading over bilateral temporal regions. Notably, comprehension was higher in slow reading (89.7 vs 73.3%) suggesting that the late integrative mechanism supports deeper understanding. These results demonstrate that reading speed reconfigures the orthographic–lexical–semantic cascade and informs reading disorders and speed-reading practices.

## Introduction

Reading is a complex cognitive process that involves decoding and integrating visual and linguistic information across multiple levels. What makes reading especially remarkable is its flexibility: skilled readers can adjust their pace over a wide range, from careful reading of a difficult text (150-400 words per minute) (Brysbaert et al., 2018; Rayner et al., 2016) to rapid skimming of texts, and still extract meaning (450-600 wpm, Carver, 1992). Reading speed can also be manipulated using rapid serial visual presentation (RSVP), in which words appear sequentially at a fixed location, reducing the need for eye movements between words (Benedetto et al., 2015). Although RSVP can support presentation rates exceeding 1,000 words per minute (Rubin & Turano, 1992), increases in speed may come at the cost of comprehension accuracy (Benedetto et al., 2015; Collins & Daniel, 2018; Miyata et al., 2012).

This raises a fundamental question about the architecture of reading: when reading speed increases, does the brain compress the processing cascade, attenuating processing across all levels, or does it selectively preserve some operations while suppressing others? Although behavioral paradigms can probe specific aspects of these processes, their outcomes do not directly reveal when individual operations occur or whether increased speed differentially affects earlier and later phases of processing. Examining the temporal dynamics of neurophysiological activity during reading can address this limitation, revealing when and at which processing levels the effects of increased speed emerge.

A small number of neurophysiological studies have examined how presentation rate shapes neural processing during reading. In event-related potential (ERP) study, Dambacher et al. (2012) manipulated the rate of word-by-word sentence presentation and examined effects of word frequency and predictability on early components and the N400, a negative deflection peaking around 400 ms after word onset that indexes semantic integration, (Kutas & Federmeier, 2011). Both effects were attenuated or shifted in time at shorter presentation rates, indicating that speed alters the temporal organization of lexical processing. For semantic processing specifically, Wlotko and Federmeier (2015) showed that increasing speed attenuates the N400 semantic similarity effect (the reduction seen for words semantically related to the expected word, reflecting predictive pre-activation) while leaving intact the basic difference between expected and unexpected words (the expectancy effect, indexing general contextual integration). Very recent MEG work points in a similar direction: a study from Messi, Bhuyain and Pylkkänen (2026) reports that faster presentation of narratives attenuates story-specific responses in the left hemisphere while preserving basic comprehension. Together, these findings suggest that speed does not uniformly attenuate the reading cascade, rather it redistributes processing across levels and time windows. However, these studies examined different aspects of processing and yielded different kinds of evidence. Dambacher et al. examined frequency and predictability effects, but did not track orthographic, lexical, and semantic features simultaneously as separate predictors; Wlotko and Federmeier examined only semantic processing; and Messi, Bhuyain and Pylkkänen examined narrative-level responses rather than word-level features. None tracked multiple linguistic features simultaneously within the same signal or separated early and late components of the same feature. As a result, it remains unknown whether speed dissociates early and late processing of a given feature, and whether its effects are homogeneous across levels.

This is the gap our study addresses. To determine whether speed reconfigures processing across orthographic, lexical, and semantic levels, we need to track all three simultaneously—and to separate early and late components of each feature, because reconfiguration could mean that some components are preserved while others are suppressed. What is needed is a method that recovers separate time courses for each predictor within the same continuous signal. Temporal response function (TRF) analysis meets this requirement by modeling each predictor separately, convolving it with its own time-lagged kernel and thereby recovering distinct early and late responses to the same feature (Brodbeck et al., 2023; Crosse et al., 2016; Gillis et al., 2022; Rogachev & Sysoeva, 2024). We have recently validated TRFs for written narrative text (Soghoyan et al., 2025). In the current study we extend this approach by applying TRF analysis to word length, word frequency, and semantic dissimilarity within the same paradigm, to examine whether the effect of speed is level-specific or uniform.

We used RSVP, in which words appear at a fixed location while the reader maintains fixation, eliminating saccades and other eye-movement confounds (Benedetto et al., 2015). Although RSVP differs from natural reading in several respects (Kornrumpf et al., 2016), it reliably elicits classical ERP components, including the N400 and P600 (Kutas & Federmeier, 2011; Kutas & Hillyard, 1984), and these components are modulated by lexical and semantic features (Metzner et al., 2017). Unlike the multi-word chunks used by Messi, Bhuyain and Pylkkänen (2026), we presented single words, for two reasons. First, this provides clean alignment between each predictor and a single word onset, which is required for TRF estimation and clearer interpretation. Second, it ensures strictly foveal presentation, so that any early semantic effect cannot be attributed to parafoveal preview of upcoming words.

Thus, the present study examined how reading speed shapes the neural encoding of orthographic, lexical, and semantic information during narrative reading. We recorded MEG while participants read stories word by word in RSVP at fast (150 ms per word) and slow (500 ms per word) rates. The fast and slow rates bracket the average fixation duration in natural reading (∼200 ms) (Gagl et al., 2022). We used narrative texts, which provide a naturalistic context in which orthographic, lexical, and semantic features vary continuously — an approach consistent with the growing use of natural stimuli in speech neuroscience (Hamilton & Huth, 2020).

We then used the TRF approach to model neural responses to word length (an orthographic cue), word frequency (a lexical cue), and semantic dissimilarity (a semantic cue). We hypothesized that speed would not uniformly attenuate processing but would have feature-specific effects, potentially dissociating early and late components of the same feature. Specifically, we predicted that fast reading would enhance early tracking of word length and frequency while preserving rapid semantic processing, whereas slow reading would additionally engage late integrative components, a pattern indicating that speed redistributes resources across levels and time windows rather than simply compressing the cascade.

## Results

### Texts comprehension

First, we assessed text comprehension by asking participants several content-related questions after the presentation of each story. While comprehension was sufficient in both conditions, the mean percentage of correct answers was significantly lower in the fast condition (M = 73.3%) than in the slow condition (M = 89.7%) (main effect of Speed (F(1, 28) = 12.52, p = .0014, η² = 0.31) in the mixed-effects analysis).

### Neural tracking during reading

To study brain neurodynamics, we used TRF analysis with a boosting algorithm implemented in the Eelbrain Python library (Brodbeck et al., 2023). We selected several predictors of interest and built separate models for each: word length (i.e., number of letters) as an orthographic cue, word frequency as a lexical cue, and semantic dissimilarity (SD) as a semantic cue. Each model was a dual model, meaning that it included two predictors: word onset (coded as 1 at the time point when a word was presented and 0 otherwise) and one of the three predictors of interest (schematic representation is shown in Figure 1). We chose to focus on dual models to isolate the contribution of each linguistic or orthographic feature while controlling for the basic sensory response associated with word presentation (Soghoyan et al., 2025). This approach allows us to directly compare the brain’s sensitivity to orthographic, lexical, and semantic cues under different reading speeds, and to assess how these effects evolve over time in the neural response.

**Figure 1.**
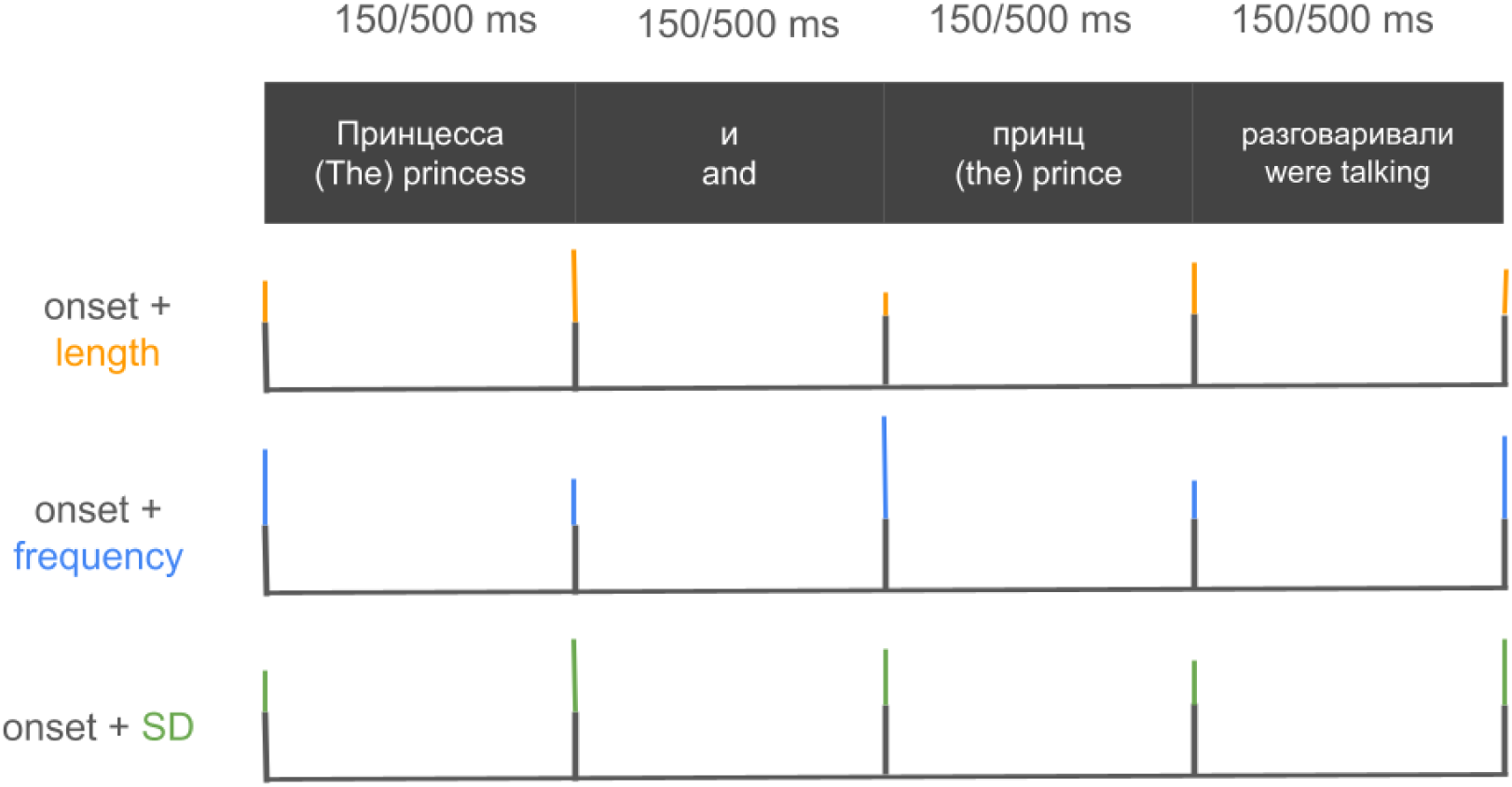
Scheme of stimuli (words) presentation and graphical representations of three types of models that were used: onset + length, onset + word frequency and onset + semantic dissimilarity (SD).

The output of the TRF analysis consisted of TRF curves, representing the model weights for each predictor, and correlation values between the predicted and the actual MEG signal for each channel. Grand-averaged TRF curves for examined predictors (length, frequency and semantic dissimilarity) obtained from dual models under both conditions (slow and fast presentation) are shown in Figure 2. Grand-averaged TRF curves for onsets for each model are shown in Supplementary material (Figure S1).

**Figure 2.**
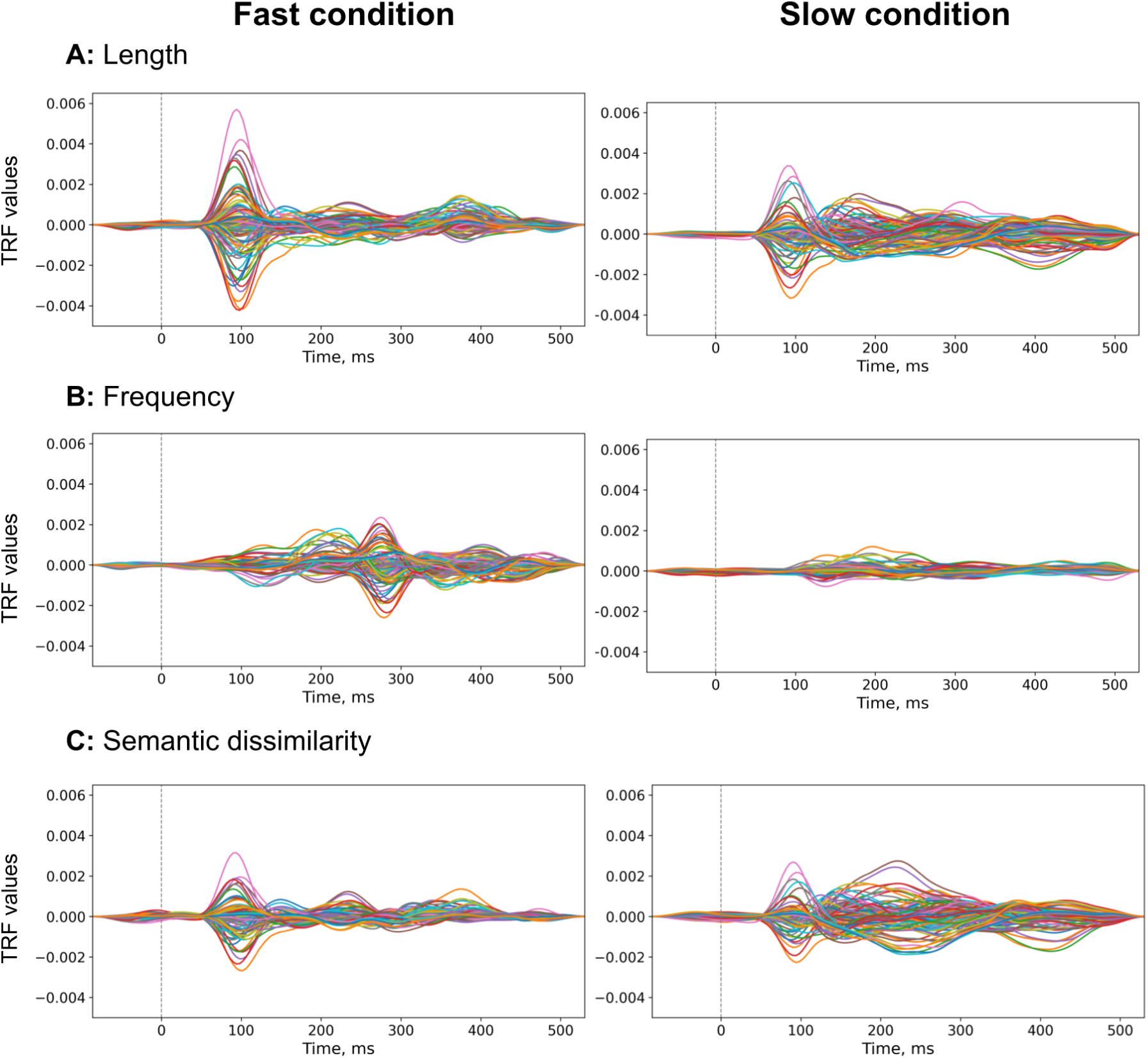
Grand average TRF curves obtained for each of examined predictors from dual models (onset + one of the predictors) in fast and slow conditions. The dashed vertical line indicates the time of word presentation. A: TRF values for Length, B: TRF values for Frequency, C: TRF values for Semantic dissimilarity.

Comparison of models built with the original versus permuted values revealed clusters of channels showing significant differences (Figure 3). For Length, significant effects were observed across nearly all channels in the slow condition and in the fast condition. For Frequency, the fast condition showed widespread differences in the temporal–occipital region, whereas in the slow condition the effects were more localized to the posterior regions. For SD, in the fast condition, significant differences were restricted to occipital and parietal channels, while in the slow condition they extended to broader topography.

**Figure 3.**
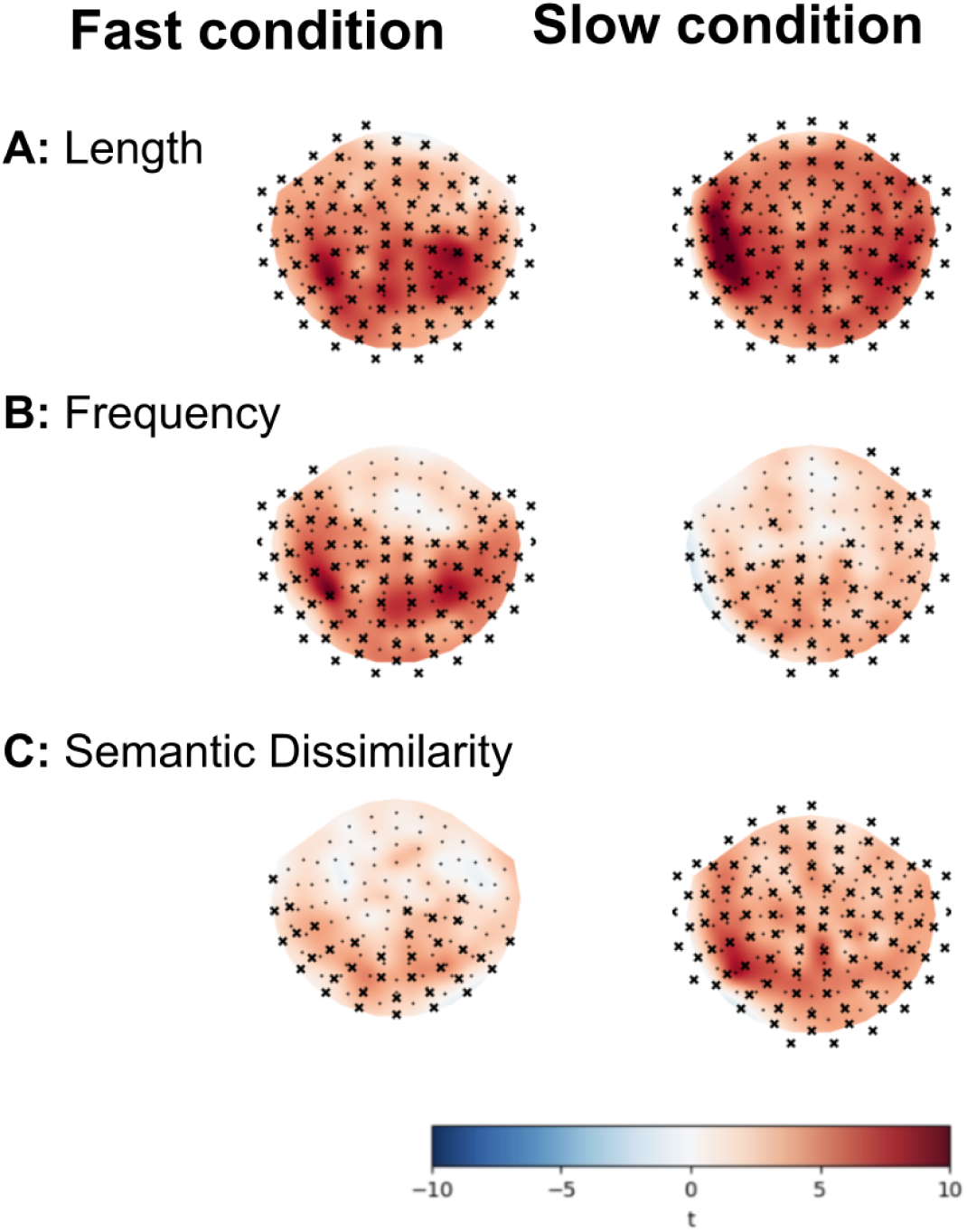
Comparison of correlations between reconstructed and recorded MEG signals for the original models versus models with randomized Length (A), Frequency (B) and Semantic Dissimilarity (C) values. Colors represent t-values, crosses indicate channels where the original model predicted the MEG signal significantly better (p < 0.05).

### Difference between fast and slow reading

To compare how neural dynamics associated with the encoding of the studied predictors differed between Fast and Slow conditions, we performed a cluster-based one-way permutation ANOVA with a within-subject factor of Condition (Fast vs. Slow presentation) separately for TRF values obtained for each predictor.

For the Length predictor, the ANOVA revealed 5 clusters. Two early clusters showed higher TRF values in the Fast condition: Cluster 1 included 18 channels localized in the right centro-parietal region (see Figure 4) within the 70–130 ms time window, t(30) = 6.71, p < .001; Cluster 2 contained 19 channels localized in the left parietal region within the 74–206 ms time window, t(30) = –7.94, p < .001. Three later clusters showed more pronounced TRF values in the Slow condition: Cluster 3 included 11 channels localized in the right temporal region within the 146–206 ms time window, t(30) = 5.14, p < .001’; Cluster 4 comprised five channels localized in the frontal region within the 198–290 ms time window, t(30) = –4.58, p < .001; Cluster 5 included 12 channels in the right temporal region within the 396–500 ms time window, t(30) = –5.12, p < .001. Overall, we observed a pronounced effect of word length on brain activity that varied with reading speed, that included both early (peaked around 100 ms), and later (> 300 ms) time windows.

**Figure 4.**
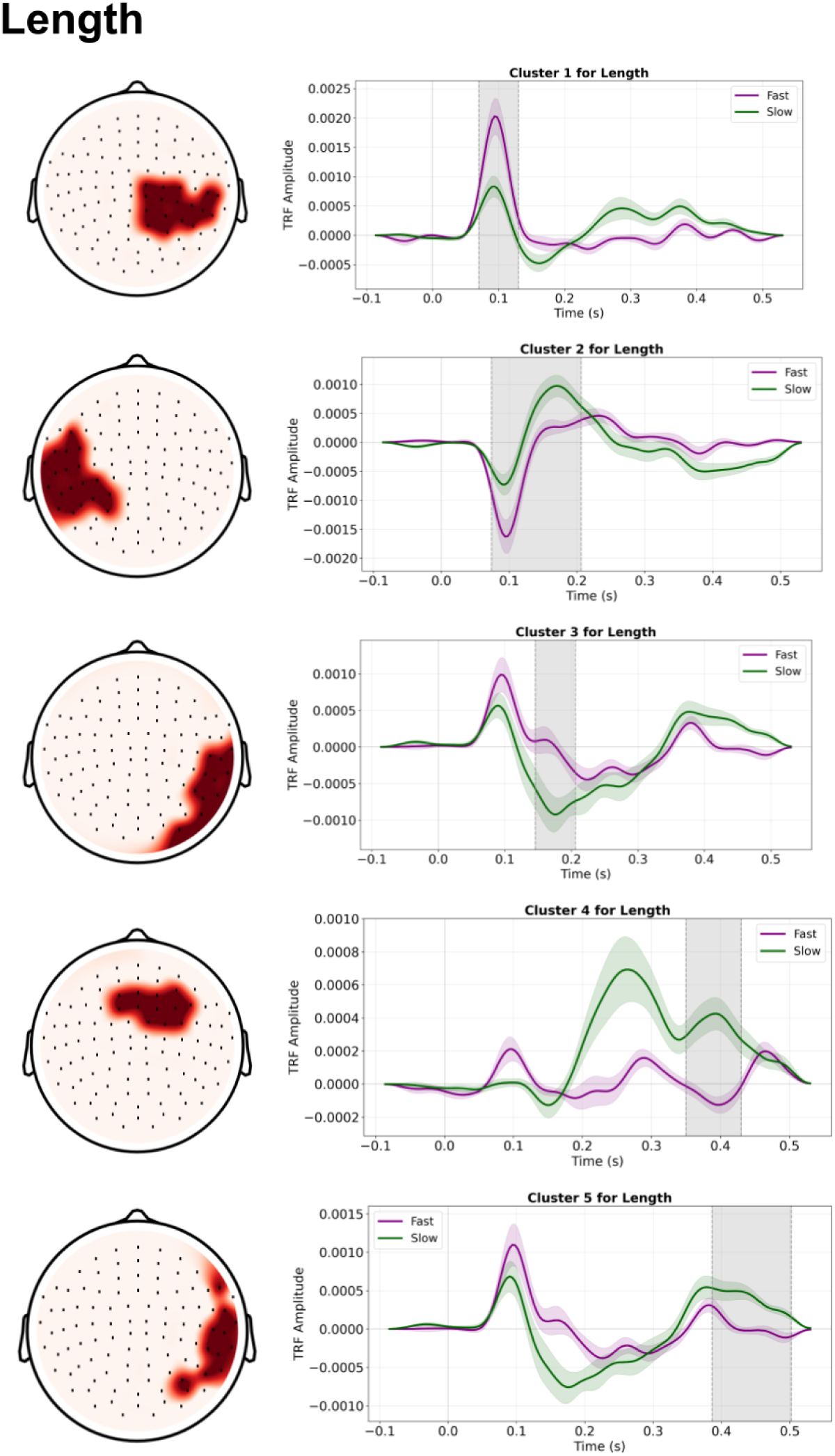
Difference in TRF values obtained for the Length predictor between Fast and Slow conditions. TRF values were averaged across all sensors within each significant cluster. The shaded region indicates the time window where the cluster is significant, and the topography is shown for this time window. The dashed line represents word presentation.

For the Frequency predictor, the ANOVA revealed four clusters, all showing more pronounced response in the Fast condition: Cluster 1—the 190–310 ms time window—included 23 channels localized in the right temporal-occipital region (see Figure 5), t(30) = 7.36, p < .001; Cluster 2—234–310 ms time window—contained 13 channels localized in the left temporal region, t(30) = –7.94, p < .001; Cluster 3—the 322–418 ms time window—included 9 channels localized in the left fronto-temporal region, t(30) = 6.92, p < .001; Cluster 4—the 386–428 ms time window—comprised 8 channels localized in the left temporal region, t(30) = –4.81, p < .001. While spotting similar brain sites, these Frequency predictor effects occurred later than effects for the Length predictor, ranging from 190 to 428 ms.

**Figure 5.**
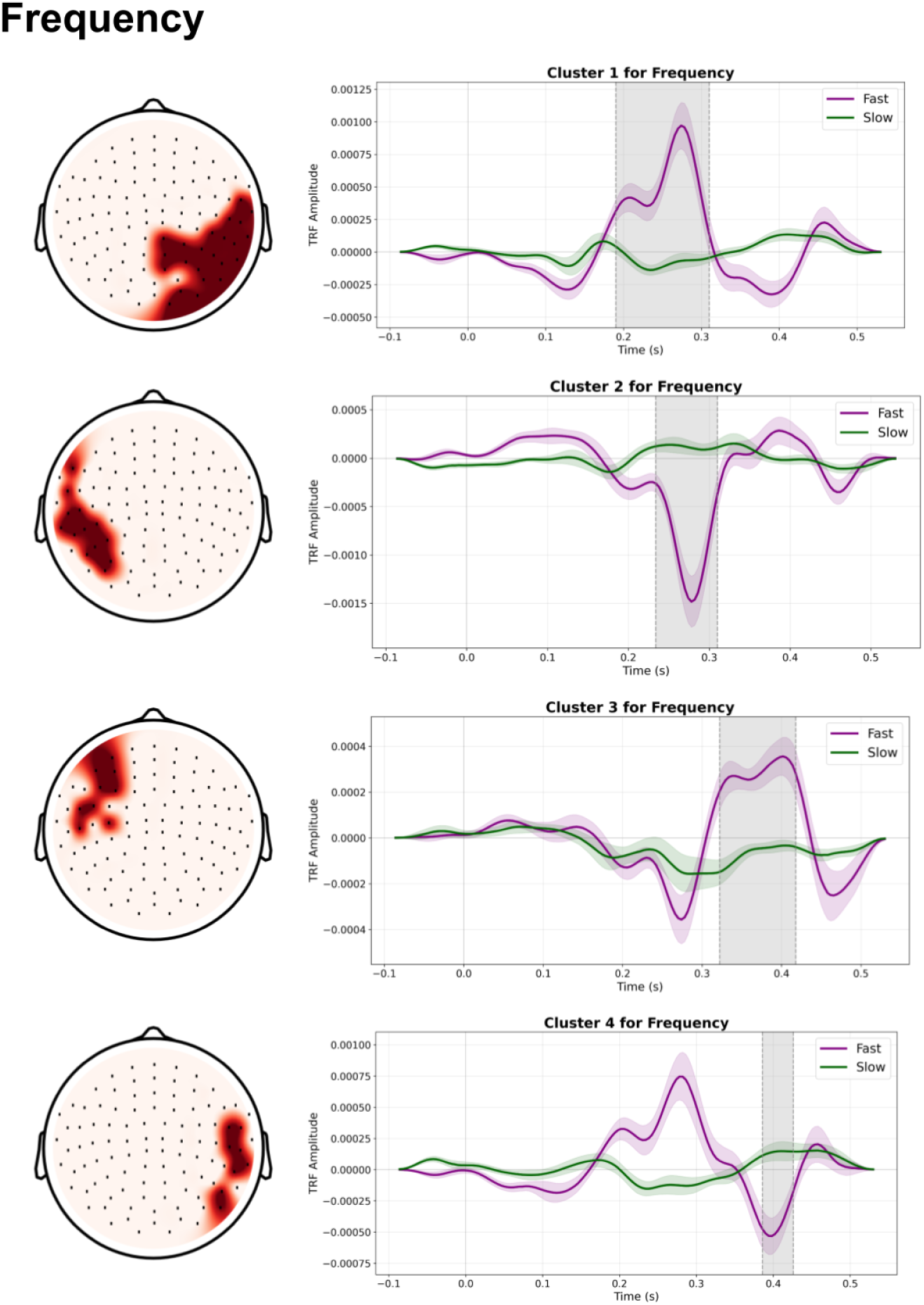
Difference in TRF values obtained for the Frequency predictor between Fast and Slow conditions. TRF values were averaged across all sensors within each significant cluster. The shaded region indicates the time window where the cluster is significant, and the topography is shown for this time window. The dashed line represents the word presentation.

For the SD predictor, the ANOVA revealed three clusters all showing higher TRF amplitude in the Slow condition: Cluster 1 included 10 channels localized in the left temporal region (Figure 6) within the 146–222 ms time window, t(30) = –5.37, p < .001; Cluster 2 contained 9 channels in the right temporal region within 162–314 ms, t(30) = –5.84, p < .001; Cluster 3 comprised 6 channels in the left temporal region within 358–482 ms, t(30) = 4.57, p < .001. Here the difference between conditions started after the clear early TRF peak at around 100 ms, seen e.g. in Figure 2C.

**Figure 6.**
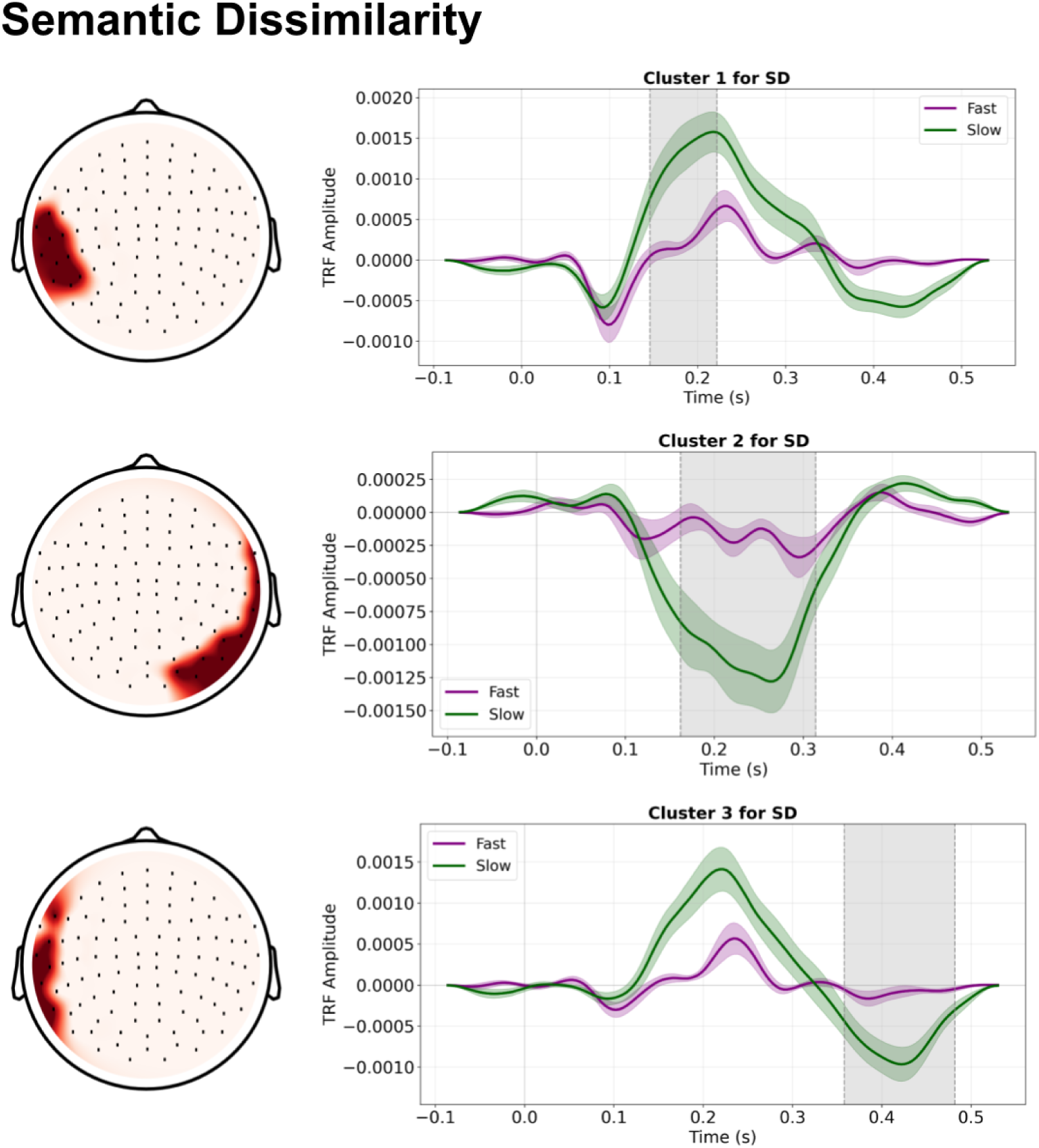
Difference in TRF values obtained for the Semantic Dissimilarity predictor between Fast and Slow conditions. TRF values were averaged across all sensors within each significant cluster. The shaded region indicates the time window where the cluster is significant, and the topography is shown for this time window. The dashed line represents the word presentation.

To confirm that this early component was reliably present, we conducted an ANOVA comparing TRF values obtained for real SD against randomized SD values (see Methods), focusing on the early time window (0–200 ms). The ANOVA revealed two significant clusters within this window for the Fast condition, with real SD TRF values significantly higher than randomized ones: Cluster 1 comprised 5 channels localized over the right parietal region (Figure 7) within the 54–126 ms time window, t(30) = –6.32, p < .001; Cluster 2 comprised 5 channels localized over the left temporal-occipital region (Figure 7) within the 62–126 ms time window, t(30) = –6.23, p < .001. While no significant clusters were observed within the 0–200 ms time window for the real vs randomized contrasts in the Slow condition, we cannot infer about the absence of rapid semantic analysis as no difference between Fast and Slow conditions emerges. Rather we suggest it as an issue for future analysis. Statistical comparisons between TRF values for real and time-randomized predictors across the broad time window, as well as additional analyses for word length and word frequency, are reported in the Supplementary Materials.

**Figure 7.**
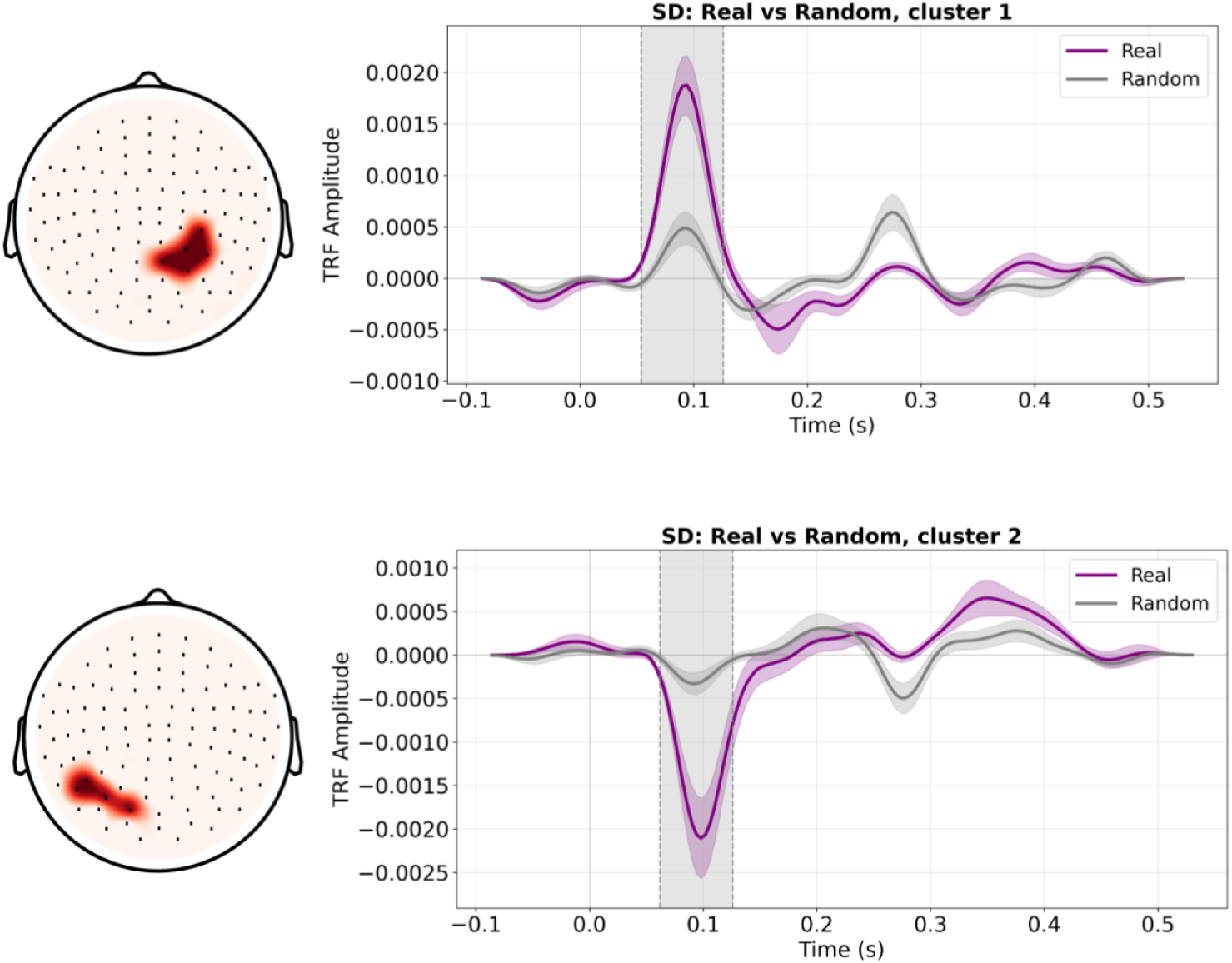
Difference in TRF values between the real Semantic Dissimilarity values (purple) and time-randomized Semantic Dissimilarity values (grey) in the Fast condition. The shaded region indicates the time window of the significant cluster, and the corresponding topography is shown for this time window. The dashed line represents word presentation onset.

## Discussion

In this study, we used TRF analysis applied to MEG data to examine how the brain encodes orthographic (word length), lexical (word frequency), and semantic (semantic dissimilarity) information during narrative reading at two speeds: fast (150 ms per word) and slow (500 ms per word). This approach, recently validated for written text perception in the visual domain (Soghoyan et al., 2025), allowed us to isolate the neural contribution of each linguistic feature while controlling for basic sensory responses to word onset. Reading speed differentially affected the three linguistic features: fast reading enhanced early word-length responses and frequency-related responses, whereas slow reading produced stronger later semantic responses. The central finding was a temporal dissociation within semantic processing: early semantic tracking remained detectable during fast reading, while later responses were reduced relative to slow reading. This pattern suggests that temporal constraints affect different stages of meaning-related processing unequally.

Word length was reliably tracked at both reading speeds, but its spatiotemporal profile differed between conditions. During fast reading, stronger responses emerged at 70–206 ms over predominantly occipito-parietal regions, consistent with rapid extraction of visual and orthographic information. Previous studies have associated word-length sensitivity with visual word-processing regions, including the left fusiform gyrus (Hauk & Pulvermüller, 2004; Schuster et al., 2016), although the sensor-level distribution observed here does not establish a specific cortical source. During slow reading, stronger responses occurred at 146–206 ms, 198–290 ms, and 398–500 ms over predominantly right fronto-temporal regions. These later effects are consistent with reports that word length can influence evoked activity over extended time windows (Assadollahi & Pulvermüller, 2001; Hauk & Pulvermüller, 2004). Together, these findings suggest that reading speed alters both the timing and the spatial distribution of word-length-related responses, potentially allowing additional processing when more time is available.

Word-frequency TRF values were consistently higher in the Fast condition across the identified clusters, with differences emerging at 190–428 ms, later than the earliest word-length effects. Their predominantly temporal and fronto-temporal distribution is compatible with the involvement of lexical and semantic processing systems (Kutas & Federmeier, 2011). Presentation-rate sensitivity has also been reported by Dambacher et al. (2012), who found earlier frequency effects at faster rates and an interaction between frequency and predictability only at their fastest rate of 280 ms per word. Although their findings do not directly establish the mechanism underlying the amplitude differences observed here, both studies indicate that temporal constraints alter the expression of lexical information during reading. Behavioural studies likewise show robust frequency effects on fixation duration (Brysbaert et al., 2018; Kliegl et al., 2004; Rayner & Duffy, 1986; Staub et al., 2010), with their magnitude varying across readers as a function of language exposure and vocabulary (Gregorová et al., 2023; Monaghan et al., 2017). One possible interpretation of our results is that frequency-related information receives greater weight under time pressure, providing a readily available cue for word recognition. This account remains a hypothesis rather than a direct demonstration of top-down gain control.

Semantic dissimilarity (SD), which indexes the semantic relationship between a word and its preceding context, was reliably tracked in both reading conditions. In the Fast condition, an early response emerged at 54–126 ms over occipito-parietal regions. Although this response was distinguishable from chance, it did not differ significantly between conditions, supporting at least the preservation of early semantic tracking during fast reading. This finding is compatible with Dambacher et al. (2012), who reported prediction effects at approximately 100–150 ms during fast RSVP reading. Evidence that broader narrative context can influence responses at similarly early latencies comes from Messi, Bhuyain and Pylkkänen (2026), who observed differences between narrative and word-list reading at 70–80 ms in bilateral visual and visual association cortex. They attributed this early sensitivity to the contextual embedding provided by narratives, compared with the later effects observed in phrase- and sentence-level studies (Fallon & Pylkkänen, 2024; Flower & Pylkkänen, 2024). Together, these findings suggest that the early SD response may reflect contextual modulation of visual word processing.

Our findings complement and significantly extend recent demonstrations of rapid parafoveal semantic processing during natural reading. Wang et al. (2025) combined MEG and eye tracking to show that semantic information from parafoveal words can be extracted as early as ∼137 ms, with orthographic information emerging even earlier at ∼68 ms, suggesting that the brain builds a parallel preview of upcoming content before fixation. Critically, our RSVP paradigm presents each word strictly foveally, eliminating any contribution from peripheral preview and isolating the brain’s response to the attended word itself. Despite this, we observed robust early semantic tracking (54–126 ms) in the Fast condition, demonstrating that rapid semantic access is not an artifact of parafoveal “leakage” but is likely a fundamental property of foveal word recognition. This convergence across parafoveal and foveal presentations supports the view that the ventral stream is intrinsically wired for ultra-rapid semantic activation (Pan et al., 2021).

The early semantic effect overlaps in time and space with the word length effect, raising the possibility that it is partially driven by orthographic confounds. However, several observations argue against a purely epiphenomenal interpretation. First, the early SD effect was the most robust predictor in the Fast condition when compared against its random counterpart within the whole time window and more so than length or frequency in this early time window, suggesting that it captures unique variance beyond what would be expected from a simple orthographic correlate. Second, behavioural results indicate that substantial comprehension was achieved in the Fast condition (73%), implying that some form of semantic processing must be preserved. Third, previous studies have demonstrated that semantic effects can emerge as early as 100–160 ms even when multiple predictors are included in the same model (Hauk et al., 2006; Neklyudova et al., 2025; Soghoyan et al., 2025), arguing against a purely collinear explanation. When considering related characteristics such as the predictability of a word’s category (e.g., abstract vs. concrete meaning), effects have been observed even earlier than 100 ms (Dambacher et al., 2009; MacGregor et al., 2012; Sysoeva et al., 2007), further supporting the idea that high-level linguistic information can influence neural activity remarkably early. Nevertheless, we acknowledge that without a full model including both length and SD simultaneously, we cannot definitively rule out collinearity; future studies with fully specified models and multivariate approaches will be needed to isolate the unique contributions of each feature.

In addition to the rapid semantic component described above, our model of dual-speed semantic architecture incorporates the traditionally accepted semantic analysis in later time windows (146–222 ms, 162–314 ms, and 358–482 ms) and showed that it dominated in the Slow condition: TRF values were significantly higher during slow reading over both right and left temporal regions, indicating the emergence of additional neural responses that reflect more elaborated or integrative semantic processing when readers have sufficient time to process contextual information. This late component aligns with the well-established N400 effect, a negative deflection peaking around 400 ms that is consistently linked to semantic processing, lexico-semantic access, and the integration of word meaning into context (Kutas & Federmeier, 2011). Indeed, previous TRF studies of natural speech have identified analogous late N400-like responses to semantic dissimilarity, with similar spatiotemporal profiles over temporal regions (Broderick et al., 2018a; Heilbron et al., 2022). Moreover, intracranial recordings have revealed complementary cortical mosaics for semantic integration, with early effects in posterior temporal cortex and later effects in inferior frontal sulcus (Murphy et al., 2023).

Our finding that the late semantic component was selectively suppressed under fast reading aligns with Wlotko and Federmeier’s (2015) observation that fast presentation can shift the comprehension system away from predictive processing. In their study, the N400 semantic similarity effect was diminished at fast rates, just as our late semantic component was absent at 150 ms per word. This convergence suggests that the late mechanism we observe may be part of a broader integrative mode that is vulnerable to temporal compression. Critically, the late system is not merely a slower version of the early one; it is selectively suppressed under time pressure. Thus, reading speed shifts the balance between rapid and slow semantic systems: fast reading preserves rapid access while suppressing the late integrative component, whereas slow reading allows both to operate. This suppression was associated with a decline in comprehension accuracy (89.7% in Slow vs. 73.3% in Fast), suggesting that the late mechanism contributes to successful text understanding. While our comprehension measure was relatively coarse and does not allow claims about specific integrative processes, this association provides convergent evidence that the late semantic response is not merely epiphenomenal but behaviorally relevant. This interpretation is also consistent with Messi, Bhuyain and Pylkkänen’s (2026) observation that fast presentation reduced story-specific neural responses even when overall behavioral performance was largely preserved, suggesting that neural measures may be more sensitive to speed-induced changes in processing depth than coarse behavioral measures. These findings are consistent with observations that speed-reading techniques emphasizing rapid lexical access may limit deeper understanding (Benedetto et al., 2015; Collins & Daniel, 2018; Miyata et al., 2012).

In conclusion, this study demonstrates that temporal response function (TRF) analysis is a powerful approach for tracking the neural dynamics of reading. We uncovered the speed-dependent reconfiguration of the orthographic → lexical → semantic cascade that provides a neural account for why comprehension declines when reading is accelerated: the late integrative mechanism, associated with better comprehension, is suppressed under time pressure,early semantic access was preserved, while lexical and early orthographic processing is enhanced. These findings have implications for understanding reading disorders, optimizing reading instruction, and revealing how the brain adapts its computational strategies to environmental demands. Future studies combining TRF analysis with multivariate approaches and source-level localization may help determine how these networks represent different types of linguistic information and whether common cortical regions support multiple levels of language processing in parallel.

## Methods

### Participants

Thirty-one adults (25 females; mean age = 31.17 ± 8.4 years, range = 18.83–54.78) participated in the study. All participants were right-handed, native Russian speakers with normal or corrected-to-normal vision and no reported neurological or psychiatric conditions. Written informed consent was obtained after a full explanation of the procedures. The study was approved by the Ethics Committee of the Institute of Higher Nervous Activity and Neurophysiology (protocol #5, dated July 18, 2023) and conducted in accordance with the ethical standards of the Declaration of Helsinki. The study was conducted at the unique research facility “Center for Neurocognitive Research (MEG-Center)” of MSUPE.

### Procedure

Participants sat comfortably in a magnetically shielded room while reading text projected by a PT-D7700E-K DLP projector (1280×1024 resolution, 60 Hz) at a viewing distance of 103 cm. To precisely track stimulus onsets, a photodetector was positioned at the edge of the screen, and its signal was transmitted to the MEG system as an auxiliary channel.

Stories were presented word-by-word using Presentation software (NeuroBehavioral Systems, Albany, CA). The texts were not specifically created for this experiment but consisted of stories from various cultures and authors, including O. Wilde, E. Farjeon, H.C. Andersen, M. Screbtsova, and Z. Topelius. Although these stories had been published, none of the participants reported prior familiarity with their content. The procedure was organized into two sessions differing in presentation speed. In the first session, each word was displayed for 150 ms without pauses; in the second, each word was shown for 500 ms.

Stories were divided into two sets: Material 1 consisted of three stories of 216, 318, and 645 words and Material 2 of two stories of 501 and 595 words. The presentation order and the presentation speed of the stimulus materials was randomized across participants using four counterbalanced conditions (see Table 1).

**Table 1.** The presentation conditions of the two materials (Material 1 and Material 2) at the two presentation rates (fast and slow) across the four experimental conditions. Columns represent the order in which materials were presented in each condition.

|  | First | Second |
|---|---|---|
| Condition 1 | Material 1, fast | Material 2, slow |
| Condition 2 | Material 2, fast | Material 1, slow |
| Condition 3 | Material 1, slow | Material 2, fast |
| Condition 4 | Material 2, slow | Material 1, fast |

This counterbalancing controlled for order effects and presentation speed across the stimulus materials. During breaks after each story, participants answered 1–3 open-ended comprehension questions per story, for a total of 12 questions across all stories. The number of questions was balanced between Materials 1 and 2. Experimenters rated responses on a 3-point scale: 2 points for correct answers, 1 point for minor errors, and 0 points for incorrect or missing responses. For each experimental condition (e.g., slow–first, fast–second, etc), we calculated the percentage of correct answers by summing scores across all stories in that condition and dividing by the maximum possible score. For three participants, responses to the comprehension questions were not saved and were therefore excluded from the analysis. The session with breaks lasted approximately 30 minutes, while the full recording session, including other tasks and preparation, took about 2.5 hours.

### MEG recording and preprocessing

MEG data were collected at the Moscow Center for Neurocognitive Research using an Elekta VectorView 306-channel MEG system (Helsinki, Finland) with built-in filters of 0.03 – 330 Hz and a sampling frequency of 1000 Hz. The system included 102 magnetometers and 204 orthogonal planar gradiometers at 102 positions. Bad channels were identified visually, and the signal was preprocessed with MaxFilter software (version 2.2.15) to reduce external noise using the temporal signal-space separation method (tSSS) and to realign data from different blocks to a standard head position. Further preprocessing was carried out using MNE-Python software (v.0.24.1) (Gramfort et al., 2013).

A one-pass, zero-phase, non-causal FIR bandpass filter (0.2 – 40 Hz) with a Hamming window (53 dB stopband attenuation, 16.5 s filter length) was applied to remove noise. MEG recordings from all stories were concatenated, and Independent Component Analysis (ICA) weights were computed on the continuous dataset. Ocular artifacts were identified and removed using ICA applied to the combined data, with an average of 0.96 ICA components rejected per participant (range: 0–2). In this study, we present sensor-level analysis for magnetometers (n=102). Since our primary interest is in capturing the global cortical activity related to semantic processing, magnetometers, with their higher sensitivity to distant sources, are well-suited for detecting these large-scale neural events (Kim & Davis, 2021).

### Predictors

#### Length

Word length was estimated as the number of letters in each word. Any punctuation marks that appeared on the screen together with the word were excluded from this count, as the analysis focused specifically on word-related processing rather than orthographic or punctuation-related effects.

#### Word frequency

Word frequency was computed using a corpus-based preprocessing pipeline implemented in Python. Text data were first normalized by converting all characters to lowercase and removing punctuation using regular expressions. The cleaned text was then tokenized into individual word forms. Given the rich inflectional morphology of the Russian language, all tokens were subsequently lemmatized to their canonical forms using the morphological analyzer pymorphy2, a morphological analyzer and generator for Russian and Ukrainian (Korobov, 2015). This step ensured that different inflected forms of the same lexical item (e.g., case or number variants) were treated as a single unit. Finally, word frequencies were calculated by counting occurrences of each lemma using a frequency distribution approach (e.g., collections.Counter), yielding a normalized representation of lexical frequency across the corpus.

#### Semantic dissimilarity

To investigate semantic processing during narrative reading, we selected semantic dissimilarity (SD) as a key parameter for each word. SD was chosen because it quantitatively reflects the degree of semantic difference between words, making it particularly relevant for examining how variations in semantic content are represented in neural activity. Unlike measures such as word surprisal, which focus on predictability within a context, semantic dissimilarity captures the meaning-based relationships between words, providing a more direct index of semantic processing (Frank & Willems, 2017). Additionally, SD was utilized because of its prior successful application in studies of natural speech processing (Broderick et al., 2018b; Frank & Willems, 2017).

Semantic dissimilarity (SD) was computed using a word vectorization approach based on Word2Vec (Mikolov et al., 2013). Initially, punctuation was removed and words were lemmatized using MorphAnalyzer from pymorph2, a morphological analyzer and generator for Russian and Ukrainian (Korobov, 2015). For each word in a sentence, a 300-dimensional semantic vector was generated using a FastText model trained on Russian language data (Grave et al., 2018). To calculate SD, we measured the correlation between the vector of the current word and the semantic context vector, then subtracted this correlation from 1. The semantic context was defined as the mean vector of all preceding words within the current sentence, following the procedure described by Broderick et al. (2018b). Using a sentence-based context helped prevent cumulative effects in SD values. For the first word of each sentence, the semantic context was taken as the average vector of the preceding sentence, thereby incorporating broader discourse context. The SD value for the very first word of each story was set to 1. No significant differences in SD values were observed between stories.

### Temporal response function (TRF)

To estimate Temporal Response Functions (TRFs), we used a boosting algorithm implemented in the Eelbrain Python library (Brodbeck et al., 2023). Boosting is a sparse regression method that incrementally builds the TRF by iteratively selecting the predictor–timepoint pair that most reduces the residual error. At each iteration, the algorithm updates the TRF by a small step toward this most informative feature, gradually constructing a model that captures the temporal dynamics of neural responses to continuous predictors. This approach is especially well-suited for TRF estimation, as it balances interpretability and robustness by promoting temporal sparsity and reducing overfitting.

We constructed models with two predictors. The first was word onset (formalized as 1 at the time point of word presentation, 0 otherwise), and the second was either the SD value, word frequency or the word length. This allowed us to assess how the inclusion of an additional predictor modulates the TRF estimated from word onsets. Overall, we obtained six TRF models: three predictors (Length, Frequency and SD) crossed with two presentation conditions (fast and slow). We used separate dual models rather than a single full model to avoid multicollinearity-induced estimation biases given the inherent correlation of linguistic features in naturalistic texts (Brodbeck et al., 2023; Hauk et al., 2006); this choice prioritizes interpretability and statistical power.

Model fitting was performed with 4-fold cross-validation to obtain unbiased estimates of model performance. Data from all stories were concatenated and then split into four blocks of equal duration. In each fold, the TRF model was trained on 75% of the data and tested on the remaining 25%. The fitting used fixed hyperparameters (delta = 0.0001, Hamming basis kernel = 0.075). Model quality was evaluated by computing the Pearson correlation coefficient between the original and reconstructed time series for each MEG channel. The analysis output consisted of TRF weights at each time point for each channel, as well as channel-wise correlation values between the original and reconstructed MEG signals.

### Statistical analysis

#### Texts comprehension

To assess the effects of presentation speed and order on text comprehension performance, we conducted a mixed-effects analysis using the R package lme4 (Bates et al., 2015). The dependent variable was the percentage of correct comprehension answers. The model included Speed (slow vs. fast) as a within-subject factor and Order (first vs. second presentation) as a between-subject factor, resulting in a 2 × 2 mixed design. A random intercept for subjects was included to account for repeated measurements within participants.

The model was fitted using restricted maximum likelihood estimation (REML). To obtain F-statistics, denominator degrees of freedom, and associated p-values, we used the Satterthwaite approximation implemented in the lmerTest package (Kuznetsova et al., 2017). Type III sums of squares were applied to evaluate the significance of main effects and their interaction. All statistical analyses were performed in R (version 4.3.1). The mean percentage of correct answers was lower in the fast condition (M = 73.3%) than in the slow condition (M = 89.7%), as confirmed by a significant main effect of Speed (F(1, 28) = 12.52, p = .0014, η² = 0.31) in the mixed-effects analysis. The main effect of Order was not significant, F(1, 28) = 1.36, p = .25, and the Speed × Order interaction showed a marginal trend but did not reach significance, F(1, 28) = 3.46, p = .073.

#### Changes in neural dynamics in the fast and slow reading conditions

We first aimed to identify clusters of channels where the TRF models provided meaningful encoding. To this end, we compared the prediction performance of the original models with their time-randomized counterparts. For this, we shuffled the values of the Length, Frequency and SD predictors, put these random numbers instead of original ones and then computed the TRF models. Using these permuted in time predictors, we obtained correlation topographies between the predicted and recorded MEG signals, parallel to those derived from the unshuffled data. To assess statistical significance, we applied cluster-based permutation testing on these correlation topographies, using a dependent-samples t-test implemented in the Eelbrain library with 10,000 permutations (two-tailed test, cluster-defining threshold p = 0.05).

To estimate how different predictors are processed by the brain during slow and fast reading, we analyzed TRF values only for predictors of interest (i.e., Length, Frequency, and semantic dissimilarity), excluding onset-related TRF components from the dual models. To identify the time windows and sensor locations where TRF responses differed between conditions, we performed a mass-univariate, cluster-based two-way permutation ANOVA using the testnd.ANOVA function from the Eelbrain toolbox (Brodbeck et al., 2023), with condition (slow vs. fast) as a within-subject factor. Clusters were defined based on sensor × time adjacency within the 0–500 ms window, and statistical significance was assessed using 10,000 permutations with a cluster-forming threshold of p < 0.001. Separate ANOVAs were conducted for TRF values corresponding to each predictor. For post hoc analyses, we performed pairwise t-tests. To reduce the likelihood of spurious effects, we retained only clusters comprising at least four adjacent sensors, thereby excluding small, spatially isolated clusters that are unlikely to reflect reliable neurophysiological activity.

We also compared TRF values obtained using the real predictors with those obtained using time-randomized predictors. Separate cluster-based permutation ANOVAs with 10,000 permutations and a cluster-forming threshold of p < 0.001 were performed for each predictor and reading condition.

## Acknowledgement

We heartily thank participants for their contribution to our study. We are also grateful to Andrey Prokofyev, Nikita Korotkov and Diana Smolskaya for their help with stimuli preparation and data collection.

## Data availability

The human participant data generated in this study are not publicly available because of ethical and privacy restrictions specified in the approved study protocol. De-identified data supporting the findings of this study may be obtained from the corresponding author upon reasonable request. Data access requests will be evaluated in accordance with the relevant institutional requirements and, where applicable, will be subject to a data use agreement. Shared data may be used for research purposes only and may not be redistributed or used beyond the scope of the approved request. Requests will normally be reviewed within four weeks.

## Author contributions

A.N. contributed to data collection, data analysis and interpretation, and wrote the original draft of the manuscript. G.S. contributed to data analysis and interpretation. O.M. contributed to project administration, supervision, and funding acquisition. O.S. contributed to the conceptualization, methodology, project administration, and supervision. All authors reviewed and edited the manuscript and approved the final version.

## References

1. Assadollahi, R., & Pulvermüller, F. (2001). Neuromagnetic evidence for early access to cognitive representations. NeuroReport, 12(2), 207.

2. Bates, D., Mächler, M., Bolker, B., & Walker, S. (2015). Fitting Linear Mixed-Effects Models Using lme4. Journal of Statistical Software, 67, 1–48. 10.18637/jss.v067.i01

3. Benedetto, S., Carbone, A., Pedrotti, M., Le Fevre, K., Bey, L. A. Y., & Baccino, T. (2015). Rapid serial visual presentation in reading: The case of Spritz. Computers in Human Behavior, 45, 352–358. 10.1016/j.chb.2014.12.043

4. Brodbeck, C., Das, P., Gillis, M., Kulasingham, J. P., Bhattasali, S., Gaston, P., Resnik, P., & Simon, J. Z. (2023). Eelbrain, a Python toolkit for time-continuous analysis with temporal response functions. eLife, 12, e85012. 10.7554/eLife.85012

5. Broderick, M. P., Anderson, A. J., Liberto, G. M. D., Crosse, M. J., & Lalor, E. C. (2018a). Electrophysiological Correlates of Semantic Dissimilarity Reflect the Comprehension of Natural, Narrative Speech. Current Biology, 28(5), 803–809.e3. 10.1016/j.cub.2018.01.080

6. Broderick, M. P., Anderson, A. J., Liberto, G. M. D., Crosse, M. J., & Lalor, E. C. (2018b). Electrophysiological Correlates of Semantic Dissimilarity Reflect the Comprehension of Natural, Narrative Speech. Current Biology, 28(5), 803–809.e3. 10.1016/j.cub.2018.01.080

7. Brysbaert, M., Mandera, P., & Keuleers, E. (2018). The Word Frequency Effect in Word Processing: An Updated Review. Current Directions in Psychological Science, 27(1), 45–50. 10.1177/0963721417727521

8. Carver, R. P. (1992). Reading Rate: Theory, Research, and Practical Implications. Journal of Reading, 36(2), 84–95.

9. Collins, W. M., & Daniel, F. (2018). The impact of reading at rapid rates on inference generation. Journal of Research in Reading, 41(3), 564–581. 10.1111/1467-9817.12125

10. Crosse, M. J., Di Liberto, G. M., Bednar, A., & Lalor, E. C. (2016). The Multivariate Temporal Response Function (mTRF) Toolbox: A MATLAB Toolbox for Relating Neural Signals to Continuous Stimuli. Frontiers in Human Neuroscience, 10. 10.3389/fnhum.2016.00604

11. Dambacher, M., Dimigen, O., Braun, M., Wille, K., Jacobs, A. M., & Kliegl, R. (2012). Stimulus onset asynchrony and the timeline of word recognition: Event-related potentials during sentence reading. Neuropsychologia, 50(8), 1852–1870. 10.1016/j.neuropsychologia.2012.04.011

12. Dambacher, M., Rolfs, M., Göllner, K., Kliegl, R., & Jacobs, A. M. (2009). Event-Related Potentials Reveal Rapid Verification of Predicted Visual Input. PLOS ONE, 4(3), e5047. 10.1371/journal.pone.0005047

13. Fallon, J., & Pylkkänen, L. (2024). Language at a glance: How our brains grasp linguistic structure from parallel visual input. Science Advances, 10(43), eadr9951. 10.1126/sciadv.adr9951

14. Flower, N., & Pylkkänen, L. (2024). The Spatiotemporal Dynamics of Bottom–Up and Top–Down Processing during At-a-Glance Reading. Journal of Neuroscience, 44(48). 10.1523/JNEUROSCI.0374-24.2024

15. Frank, S. L., & Willems, R. M. (2017). Word predictability and semantic similarity show distinct patterns of brain activity during language comprehension. Language, Cognition and Neuroscience, 32(9), 1192–1203. 10.1080/23273798.2017.1323109

16. Gagl, B., Gregorova, K., Golch, J., Hawelka, S., Sassenhagen, J., Tavano, A., Poeppel, D., & Fiebach, C. J. (2022). Eye movements during text reading align with the rate of speech production. Nature Human Behaviour, 6(3), 429–442. 10.1038/s41562-021-01215-4

17. Gillis, M., Van Canneyt, J., Francart, T., & Vanthornhout, J. (2022). Neural tracking as a diagnostic tool to assess the auditory pathway. Hearing Research, 426, 108607. 10.1016/j.heares.2022.108607

18. Gramfort, A., Luessi, M., Larson, E., Engemann, D. A., Strohmeier, D., Brodbeck, C., Goj, R., Jas, M., Brooks, T., Parkkonen, L., & Hämäläinen, M. (2013). MEG and EEG data analysis with MNE-Python. Frontiers in Neuroscience, 7, 267. 10.3389/fnins.2013.00267

19. Grave, E., Bojanowski, P., Gupta, P., Joulin, A., & Mikolov, T. (2018). *Learning Word Vectors for 157 Languages* (arXiv:1802.06893). arXiv. 10.48550/arXiv.1802.06893

20. Gregorová, K., Turini, J., Gagl, B., & Võ, M. L.-H. (2023). Access to meaning from visual input: Object and word frequency effects in categorization behavior. Journal of Experimental Psychology. General, 152(10), 2861–2881. 10.1037/xge0001342

21. Hamilton, L. S., & Huth, A. G. (2020). The revolution will not be controlled: Natural stimuli in speech neuroscience. *Language*, Cognition and Neuroscience, 35(5), 573–582. 10.1080/23273798.2018.1499946

22. Hauk, O., Davis, M. H., Ford, M., Pulvermüller, F., & Marslen-Wilson, W. D. (2006). The time course of visual word recognition as revealed by linear regression analysis of ERP data. NeuroImage, 30(4), 1383–1400. 10.1016/j.neuroimage.2005.11.048

23. Hauk, O., & Pulvermüller, F. (2004). Effects of word length and frequency on the human event-related potential. Clinical Neurophysiology, 115(5), 1090–1103. 10.1016/j.clinph.2003.12.020

24. Heilbron, M., Armeni, K., Schoffelen, J.-M., Hagoort, P., & de Lange, F. P. (2022). A hierarchy of linguistic predictions during natural language comprehension. Proceedings of the National Academy of Sciences, 119(32), e2201968119. 10.1073/pnas.2201968119

25. Kim, J. A., & Davis, K. D. (2021). Magnetoencephalography: Physics, techniques, and applications in the basic and clinical neurosciences. Journal of Neurophysiology, 125(3), 938–956. 10.1152/jn.00530.2020

26. Kliegl, R., Grabner, E., Rolfs, M., & Engbert, R. (2004). Length, frequency, and predictability effects of words on eye movements in reading. European Journal of Cognitive Psychology. (world). 10.1080/09541440340000213

27. Kornrumpf, B., Niefind, F., Sommer, W., & Dimigen, O. (2016). Neural Correlates of Word Recognition: A Systematic Comparison of Natural Reading and Rapid Serial Visual Presentation. Journal of Cognitive Neuroscience, 28(9), 1374–1391. 10.1162/jocn_a_00977

28. Korobov, M. (2015). Morphological Analyzer and Generator for Russian and Ukrainian Languages. In M. Yu. Khachay, N. Konstantinova, A. Panchenko, D. Ignatov, & V. G. Labunets (Eds.), Analysis of Images, Social Networks and Texts (pp. 320–332). Springer International Publishing. 10.1007/978-3-319-26123-2_31

29. Kutas, M., & Federmeier, K. D. (2011). Thirty years and counting: Finding meaning in the N400 component of the event-related brain potential (ERP). Annual Review of Psychology, 62, 621–647. 10.1146/annurev.psych.093008.131123

30. Kutas, M., & Hillyard, S. A. (1984). Brain potentials during reading reflect word expectancy and semantic association. Nature, 307(5947), 161–163. 10.1038/307161a0

31. Kuznetsova, A., Brockhoff, P. B., & Christensen, R. H. B. (2017). lmerTest Package: Tests in Linear Mixed Effects Models. Journal of Statistical Software, 82, 1–26. 10.18637/jss.v082.i13

32. MacGregor, L. J., Pulvermüller, F., van Casteren, M., & Shtyrov, Y. (2012). Ultra-rapid access to words in the brain. Nature Communications, 3(1), 711. 10.1038/ncomms1715

33. Messi, A.-P., Bhuyain, A., & Pylkkanen, L. (2026). Temporal constraints on the neural signatures of narrative processing. eLife, 15. 10.7554/eLife.112198.1

34. Metzner, P., von der Malsburg, T., Vasishth, S., & Rösler, F. (2017). The Importance of Reading Naturally: Evidence From Combined Recordings of Eye Movements and Electric Brain Potentials. Cognitive Science, 41 *Suppl 6*, 1232–1263. 10.1111/cogs.12384

35. Mikolov, T., Chen, K., Corrado, G., & Dean, J. (2013). *Efficient Estimation of Word Representations in Vector Space* (arXiv:1301.3781). arXiv. 10.48550/arXiv.1301.3781

36. Miyata, H., Minagawa-Kawai, Y., Watanabe, S., Sasaki, T., & Ueda, K. (2012). Reading Speed, Comprehension and Eye Movements While Reading Japanese Novels: Evidence from Untrained Readers and Cases of Speed-Reading Trainees. PLOS ONE, 7(5), e36091. 10.1371/journal.pone.0036091

37. Monaghan, P., Chang, Y.-N., Welbourne, S., & Brysbaert, M. (2017). Exploring the relations between word frequency, language exposure, and bilingualism in a computational model of reading. Journal of Memory and Language, 93, 1–21. 10.1016/j.jml.2016.08.003

38. Murphy, E., Forseth, K. J., Donos, C., Snyder, K. M., Rollo, P. S., & Tandon, N. (2023). The spatiotemporal dynamics of semantic integration in the human brain. Nature Communications, 14, 6336. 10.1038/s41467-023-42087-8

39. Neklyudova, A., Soghoyan, Gurgen, Martynova, Olga, & and Sysoeva, O. (2025). Rapid semantic processing: An MEG study of narrative text reading. Language, Cognition and Neuroscience, 0(0), 1–9. 10.1080/23273798.2025.2493205

40. Pan, Y., Frisson, S., & Jensen, O. (2021). Neural evidence for lexical parafoveal processing. Nature Communications, 12(1), 5234. 10.1038/s41467-021-25571-x

41. Rayner, K., & Duffy, S. A. (1986). Lexical complexity and fixation times in reading: Effects of word frequency, verb complexity, and lexical ambiguity. Memory & Cognition, 14(3), 191–201. 10.3758/bf03197692

42. Rayner, K., Schotter, E. R., Masson, M. E. J., Potter, M. C., & Treiman, R. (2016). So Much to Read, So Little Time: How Do We Read, and Can Speed Reading Help? Psychological Science in the Public Interest, 17(1), 4–34. 10.1177/1529100615623267

43. Rogachev, A., & Sysoeva, O. (2024). Neural tracking of natural speech in children in relation to their receptive speech abilities. Cognitive Systems Research, 86, 101236. 10.1016/j.cogsys.2024.101236

44. Rubin, G. S., & Turano, K. (1992). Reading without saccadic eye movements. Vision Research, 32(5), 895–902. 10.1016/0042-6989(92)90032-E

45. Schuster, S., Hawelka, S., Hutzler, F., Kronbichler, M., & Richlan, F. (2016). Words in Context: The Effects of Length, Frequency, and Predictability on Brain Responses During Natural Reading. *Cerebral Cortex (New York*, NY), 26(10), 3889–3904. 10.1093/cercor/bhw184

46. Soghoyan, G., Neklyudova, A., Martynova, O., & Sysoeva, O. (2025). Methodological Advances in Encoding Models of brain: Applying Temporal Response Functions to Magnetoencephalography for Written Text Perception. NeuroImage, 121484. 10.1016/j.neuroimage.2025.121484

47. Staub, A., White, S. J., Drieghe, D., Hollway, E. C., & Rayner, K. (2010). Distributional effects of word frequency on eye fixation durations. Journal of Experimental Psychology. Human Perception and Performance, 36(5), 1280–1293. 10.1037/a0016896

48. Sysoeva, O. V., Ilyuchenok, I. R., & Ivanitsky, A. M. (2007). Rapid and slow brain systems of abstract and concrete words differentiation. International Journal of Psychophysiology, 65(3), 272–283. 10.1016/j.ijpsycho.2007.05.003

49. Wang, L., Frisson, S., Pan, Y., & Jensen, O. (2025). Fast hierarchical processing of orthographic and semantic parafoveal information during natural reading. Nature Communications, 16(1), 8893. 10.1038/s41467-025-63916-y

50. Wlotko, E. W., & Federmeier, K. D. (2015). Time for prediction? The effect of presentation rate on predictive sentence comprehension during word-by-word reading. Cortex; a Journal Devoted to the Study of the Nervous System and Behavior, 68, 20–32. 10.1016/j.cortex.2015.03.014

